# Macrophage-mediated neuroinvasion by *Francisella tularensis* elicits neuroinflammation and behavioral alterations

**DOI:** 10.64898/2026.12.07.772106

**Authors:** Mireya G. Ramos-Muniz, Anahis Tena, Genevieve Ramirez, Samuel Castillo, Salma Saenz, Valeria Silva, Ashley Payan, Aylin Sanchez, Rebekah Hightower, Alexandra Pon, Devin Jones, Charles T. Spencer

## Abstract

*Francisella tularensis* is a facultative intracellular bacterial pathogen capable of systemic dissemination and severe inflammatory disease. Although neurological complications of tularemia have been reported, the mechanisms underlying central nervous system (CNS) involvement and the associated neuroinflammatory consequences remain poorly understood. We investigated whether peripheral *F. tularensis* subsp. *holarctica* live vaccine strain (LVS) infection promotes CNS bacterial dissemination, the contribution of infected macrophages to neurovascular trafficking, and the inflammatory and behavioral changes associated with infection. Viable LVS was recovered from perfused brain tissue following peripheral infection and bacterial fluorescence was detected in association with resident microglia and astrocytes. Peripheral macrophages represented the predominant LVS-positive cellular population recovered from infected brains. Depletion of CD11b-expressing myeloid cells markedly reduced brain-associated bacterial signal, while LVS infection enhanced macrophage migration across brain endothelial monolayers, particularly under MCP-1-directed chemotactic conditions. CNS bacterial localization was accompanied by increased inflammatory cytokine concentrations and inflammasome activation in infected microglia leading to the production of inflammatory cytokines. Following recovery from acute infection, mice exhibited altered exploratory and stress-related behavioral responses, including increased immobility during forced-swim and tail-suspension testing, without consistent evidence of generalized locomotor or spatial-learning impairment. The inflammatory responses and behavioral alterations following recovery suggest that the consequences of systemic intracellular bacterial infection may extend beyond acute peripheral disease. These findings identify macrophage-associated neurovascular trafficking as a potential mechanism of *Francisella* CNS involvement and provide a framework for investigating infection-associated neuroinflammation and its neurological consequences.

## Introduction

*Francisella tularensis* is a facultative intracellular bacterium responsible for tularemia, a potentially severe zoonotic disease (1,2). The organism exhibits a pronounced capacity to survive and replicate within host phagocytic cells, particularly macrophages, enabling systemic dissemination and contributing to the development of widespread inflammatory responses(3). Although tularemia primarily manifests as ulceroglandular, glandular, pneumonic, or typhoidal disease (1), neurological complications, including meningitis, have been documented in human infections (4). However, CNS involvement remains poorly characterized, and the mechanisms by which *F. tularensis* reaches neural tissues are largely unknown. Importantly, the limited clinical recognition of tularemic meningitis does not necessarily exclude more subtle forms of CNS involvement during systemic infection. Whether peripheral *F. tularensis* infection results in bacterial localization within brain parenchyma, engagement of resident neural immune cells, or inflammatory consequences extending beyond the acute infectious period remains unresolved.

The blood-brain barrier (BBB) provides a highly regulated interface between the peripheral circulation and the CNS, restricting microbial entry while permitting selective immune surveillance and leukocyte trafficking (5,6). Nevertheless, several neuroinvasive bacterial pathogens have evolved mechanisms to overcome this barrier, including direct invasion of brain microvascular endothelial cells (transcellular), disruption of intercellular junctions (paracellular), and migration within infected leukocytes. The latter mechanism, commonly referred to as Trojan-horse neuroinvasion, allows intracellular pathogens to exploit physiological immune-cell trafficking to gain access to otherwise protected neural compartments. Given the intracellular lifestyle of *F. tularensis* and its capacity to infect peripheral myeloid populations, infected macrophages represent a plausible vehicle for bacterial transport across the neurovascular interface.

Once microbial organisms or their products reach the CNS, resident glial populations provide an essential first line of innate immune defense. Microglia function as tissue-resident immune sentinels capable of recognizing microbial and damage-associated signals, whereas astrocytes contribute to inflammatory regulation, neuronal homeostasis, and maintenance of the neurovascular environment (7,8). Activation of these populations can promote antimicrobial defense through cytokine production and recruitment of additional immune cells. However, excessive or sustained glial activation can also disrupt neural homeostasis and amplify neuroinflammatory injury. In peripheral *F. tularensis* infection, intracellular bacterial recognition engages innate immune pathways that include inflammasome-associated signaling and the production of inflammatory mediators (9–11). Whether comparable inflammatory pathways are engaged following bacterial localization within CNS-associated cells and how peripheral and resident immune populations collectively shape the resulting neuroinflammatory response, remain incompletely understood.

The consequences of CNS infection may extend beyond microbial clearance, particularly when inflammatory signaling affects neural regions involved in cognition, emotional regulation, and behavioral adaptation. The hippocampus is especially relevant because of its roles in learning, memory, and stress-related responses, as well as its sensitivity to changes in inflammatory signaling (12). Experimental studies across several inflammatory and infectious disease models have demonstrated that systemic immune activation can alter glial function, cytokine signaling, and neural processes associated with behavior (13). However, the extent to which these effects reflect direct CNS infection, peripheral inflammatory signaling, or their combined influence remains difficult to distinguish. This distinction is particularly relevant for intracellular pathogens capable of systemic dissemination. Although *F. tularensis* produces substantial peripheral immune activation, it remains unclear whether infection is accompanied by regional bacterial localization and neuroinflammatory changes within the brain or whether behavioral alterations persist following recovery from acute illness.

In this study, we investigated the capacity of peripherally administered *F. tularensis* subsp. *holarctica* live vaccine strain (LVS) to access the CNS and examined the cellular and inflammatory consequences of brain-associated bacterial localization. Using complementary *in vivo* and *in vitro* approaches, we characterized the temporal appearance of viable bacteria in perfused brain tissue, identified bacterial associations with infiltrating myeloid cells and resident glial populations, and evaluated the contribution of peripheral macrophages to CNS entry. We further examined brain-associated inflammatory responses, inflammasome-related signaling, and the regional distribution of bacterial signal within the hippocampus. Finally, we assessed behavioral outcomes following recovery from acute infection to determine whether peripheral *F. tularensis* infection was associated with persistent changes in cognitive or stress-related responses. Together, these investigations establish a framework for understanding how systemic intracellular bacterial infection may engage the neuroimmune axis through macrophage-associated CNS entry and subsequent inflammatory responses.

## Materials and methods

### Ethics Statement

All animal procedures were carried out in accordance with the Guide for the Care and Use of Laboratory Animals(14) and approved by the Institutional Animal Care and Use Committee (IACUC) under protocol A-201809-1.

### Animals

Male C57BL/6J mice (strain #000664) and B6.FVB-Tg(ITGAM-HBEGF) CD11b-DTR mice (strain #006000) were obtained from Jackson Laboratories (15). All animals were maintained in the vivarium of the Bioscience Research Building or Interdisciplinary Research Building at the University of Texas at El Paso on a 12 h light/dark cycle with ad libitum access to food and water. Experiments used mice between 6 and 12 weeks of age, depending on the study. Animals were assigned to groups without selection based on baseline clinical characteristics, and prespecified humane endpoints were applied uniformly across groups. Animals were anesthetized with 5% Isoflurane by inhalation for induction and 3% Isoflurane to maintain anesthesia as needed. Euthanasia occurred following AVMA guidelines with either 5% Isoflurane or CO_2_ asphyxiation followed by cervical dislocation.

### Bacteria

For long-term preservation, bacterial suspensions were prepared in a cryoprotectant solution consisting of 15% glycerol in phosphate-buffered saline (PBS). *F. tularensis* subsp. *holarctica* LVS (Denise Monack) cultures were initiated by inoculating bacterial suspensions onto Mueller–Hinton agar plates supplemented with 1% IsovitaleX (BD Bioscience) and 5% defibrinated sheep blood (Quad Five) to support optimal growth. Blood plates were incubated for 48 h at 37°C under standard aerobic conditions. Post-incubation, bacterial colonies were harvested by scraping, dispersed into a homogeneous suspension, aliquoted into single-use tubes, and frozen until further use. For some experiments, the bacteria was stained with BacLight Red (Invitrogen, B-35001) following the manufacturer’s protocol. Briefly, 1 x 10^8^ CFU/mL were incubated with dye at a final concentration of 1 µM for 30 minutes at room temperature. Bacteria were washed twice with PBS prior to single use aliquoting, freezing and CFU determination. Aliquots were stored at −80°C to maintain viability and stability until use. Bacterial concentration (CFU) was determined from 4 randomly selected single-use aliquots by serial dilution plating at the generation of a new batch of single-use aliquots and every 6 months thereafter. To avoid known virulence differences in LVS grown in different media, all experiments were completed using LVS batches grown from a single stock vial without subculture.(16) For experimental use, single-use frozen aliquots were quickly thawed and gradually diluted in sterile PBS to the necessary concentration using the average calculated CFU for the lot. Following administration, the diluted LVS was plated to determine actual CFU inoculum.

### LVS Challenge

50 µL containing 1 × 10^6^ CFU LVS diluted in sterile PBS was injected intradermally into the flank above the hindquarters of 8-12 week old mice anesthetized with 3–5% isoflurane inhalation. Animals were monitored every 12 h post-infection for the first 48 h and every 8 h thereafter. All animals were weighed before inoculation and every morning thereafter. An animal was considered terminal and humanely euthanized per AVMA standards when it had lost 20% of its baseline weight. In addition, animals were checked for clinical symptoms of disease and considered terminal when lethargic and immobile with prodding. Significance was calculated by Mantel-Cox test.

### Flow cytometry

Organs were processed using a glass Dounce homogenizer or spleen screen. Red blood cells were lysed using Ammonium-Chloride-Potassium (ACK) lysis buffer for 30 s, followed by inactivation with FACS buffer (PBS + 4% FBS). Cell suspensions were filtered through a 70 µm cell strainer to remove debris. Single cell suspensions were incubated with Fc block/Fc Shield (Tonbo Bioscience: 70-0161-U100) for 15 min at 4°C to prevent nonspecific antibody binding.

### Perfusion, organ burden and microscopy

Animals were euthanized and transcardially perfused with sterile PBS to reduce blood-associated contamination. Spleen, liver, lung, and brain were harvested, homogenized, serially diluted, and plated for viable CFU. For brain kinetics, brains were collected at serial intervals beginning 24 h after infection and continuing through at least 84 h. The assay limit of detection was recorded for each experiment. Perfused brains were fixed, cryoprotected, frozen, and sectioned coronally at 30 µm. Sections were blocked and permeabilized before labeling microglia with IBA1, astrocytes with GFAP, neurons with NeuroTrace or NeuN, and nuclei with DAPI where indicated. Images were acquired with Zeiss LSM confocal systems using 20×, 40× oil, or 63× oil objectives. Brains from uninfected animals were processed in parallel and used to determine threshold for BacLight Red-labeled bacteria. Unstained sections and sections stained with secondary alone were likewise used to determine threshold for mammalian proteins. Z-stacks and orthogonal projections were used to evaluate intracellular bacterial localization.

### Hippocampal region analysis

Bacterial signal was quantified in dentate gyrus, CA3, and CA1 in infected mice aged 6, 8, or 12 weeks. Image fields measured 320 × 320 µm and bacteria were counted in defined quadrants using ImageJ. Microglial morphology was evaluated qualitatively by soma enlargement and process retraction. Counts were summarized by region and age.

### Brain cell isolation and flow cytometry

Perfused brains were mechanically dissociated in HBSS using two-step glass Dounce homogenizers. Leukocytes were enriched at a 30%/70% Percoll interface, blocked for Fc receptors, stained with surface and intracellular antibody panels, and analyzed by conventional or imaging flow cytometry. Populations included infiltrating peripheral macrophages, microglia, astrocytes, and oligodendrocytes as defined by the available antibody panels. Bacterial fluorescence was quantified as the fraction of positive cells and mean fluorescence intensity.

### Macrophage depletion

CD11b-DTR mice (15) received diphtheria toxin at 15 ng/g 24 h before LVS inoculation and again 24 h after inoculation. Control groups included infected C57BL/6 mice receiving toxin and infected CD11b-DTR mice without toxin. Brains were collected beginning approximately 42 h after infection, perfused, assessed by CFU counting, and analyzed by flow cytometry for myeloid populations and bacterial fluorescence.

### In vitro blood-brain barrier migration assay

Bend.3 endothelial cells were seeded on 8-µm-pore Transwell inserts and cultured until transendothelial electrical resistance reached the prespecified range (17–19). Splenic CD11b-positive cells were purified magnetically, infected with LVS at an MOI of 30, treated with gentamicin, fluorescently labeled, and added to the upper chamber with or without MCP-1 in the lower chamber. Migration was assessed after 24 h.

### Brain cytokine and gene expression analyses

PBS-perfused brains were homogenized, clarified, and analyzed by multiplex bead-based immunoassay using the MilliporeSigma Mouse Th17 Milliplex 96-well assay (MT17MAG47K-PX25) according to the manufacturer’s protocol. This multiplex assay quantitatively measured IL-17E/IL-25, GM-CSF, IFN-γ, MIP-3α/CCL20, IL-1β, IL-2, IL-4, IL-5, IL-6, IL-21, IL-22, IL-28B, IL-10, IL-23, IL-12p70, IL-27, IL-13, IL-15, IL-17A, IL-17F, IL-33, IL-31, TNF-β, TNF-α, and CD40L in individual animals. For gene expression, brains were cut rostral-to-caudal into eight approximately 1.5-mm slices. RNA was extracted using a RNeasy Lipid Tissue kit (Qiagen) and analyzed by real-time RT-PCR using the CYBRFast one-step RT-qPCR kit (Tonbo Biosciences, San Diego, CA) and the StepOne Real-Time PCR System (Applied Biosystems, Foster City, CA). ΔCt values were calculated by comparison with GAPDH/actin expression levels, and ΔΔCt values were calculated by comparison with the average Ct value of uninfected macrophages; results are reported as fold changes in expression.

### Inflammasome imaging in astrocytes and microglia

Astrocyte and microglial cultures were infected with LVS under the reported culture conditions. Fixed cells were stained for AIM2 and ASC and imaged by confocal microscopy. Increased yellow signal from AIM2-ASC colocalization was interpreted as evidence consistent with inflammasome assembly, together with infection associated morphology (11).

### Behavioral testing

Six-week-old male C57BL/6 mice received LVS or PBS and recovered for 10 days. Separate cohorts were evaluated in forced swim, tail suspension, novel object recognition, Y-maze, or Morris water maze paradigms (20–23). The cohort used for tail suspension also underwent forced swim testing. Body weight and locomotor measures were used to evaluate residual sickness or gross motor impairment. Behavioral outcomes included latency to immobility, total immobility, object exploration, arm entries, platform latency, target-quadrant time, and target-quadrant entries.

### Statistical analysis

Statistical analyses were performed using GraphPad Prism 11.1. The experimental unit was an individual animal for *in vivo* studies and an independently performed experiment for *in vitro* studies. Technical replicate wells were averaged before statistical analysis. Survival curves were compared using the log-rank Mantel-Cox test. Comparisons between two independent groups were performed using an unpaired two-tailed t test when parametric assumptions were met or a Mann-Whitney U test otherwise. Comparisons involving three or more groups were performed using one-way or two-way ANOVA, as appropriate, followed by Holm–Šídák multiple-comparison testing. For multiplex cytokine analyses, multiplicity across the cytokine panel was controlled using the Benjamini–Hochberg false discovery rate procedure with Q=0.05. Other animal experiments were repeated as specified in the corresponding legends. A two-sided adjusted P value below 0.05 was considered statistically significant.

## Results

### Peripheral F. tularensis infection results in transient recovery of viable bacteria from perfused brain tissue

To determine whether peripheral *F. tularensis* infection results in bacterial dissemination to the CNS, C57BL/6 mice were infected intradermally with *F. tularensis* LVS, and bacterial burdens were quantified in peripheral organs and perfused brain tissue. Consistent with systemic dissemination, viable LVS was recovered from the spleen, liver, and lungs following infection (Figure 1A). Importantly, viable bacteria were also recovered from perfused brain homogenates, although at substantially lower levels than that detected in peripheral organs.

**Figure 1.**
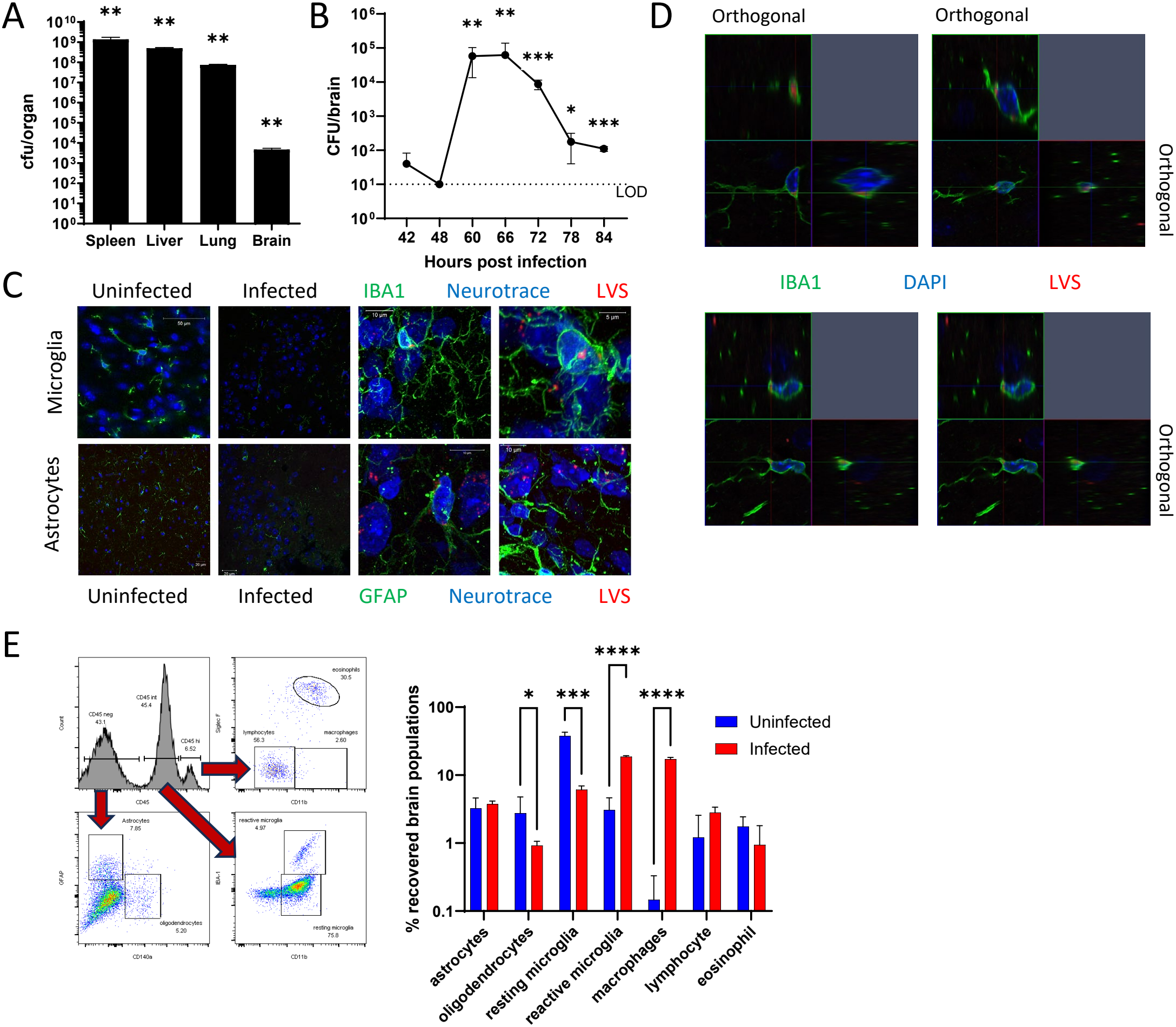
Peripheral *F. tularensis* invades the brain and infects microglia and astrocytes. Mice were inoculated intradermally with BacLight Red-labeled *F. tularensis* LVS in the flank above the hind quarters and neuroinvasion into the brain parenchyma was quantified. A) 48 hours post-inoculation (hpi) colony forming units were recoverable from the peripheral organs, spleen, lung and liver, and from perfused brain tissue. Bars represent mean cfu ± SD. **p < 0.005 by one-sample ratio t test against a hypothetical value of 1, n=3. B) Time course of the accumulation of LVS in the brain. Perfused brains from inoculated mice were serially plated for cfu quantification every 8 hpi. Points represent mean cfu ± SD. *p < 0.05, **p < 0.01, ***p < 0.001 by one-sample ratio t test against a hypothetical value of 1, n=3 C) Immunofluorescence microscopy of BacLight Red-labeled LVS-infected and uninfected brain sections reveal microglia and astrocyte infection. Perfused brains were frozen, sectioned, and stained for Iba-1 (top row, green), GFAP (bottom row, green), and Neurotrace (blue). D) Orthogonal projections of 3D z-stack images of infected brains verified that infecting LVS (red) was inside the cell membrane (green). E) Cell types recovered from the brains of uninfected and infected animals. Leukocytes were isolated by Percoll density gradient centrifugation from perfused animals and analyzed for immune cell subsets by flow cytometry. Bars represent mean ± SD. *p < 0.05, **p < 0.01, ***p <0.001, ****p<0.0005 by two-way ANOVA followed by Holm-Šídák multiple comparison test, n=5-17.

To characterize the kinetics of CNS-associated bacterial dissemination, bacterial burdens were evaluated at sequential intervals following infection. Viable LVS was first detected in perfused brain homogenates 42 hours post-inoculation (hpi) (Figure 1B). Brain-associated bacterial burdens subsequently increased between 48 and 60 hpi before declining at later time points. These findings demonstrate that peripheral LVS infection is associated with an influx and clearance of recoverable viable bacteria within the brain. Because animals were transcardially perfused before tissue collection, these observations are consistent with bacterial dissemination beyond the freely circulating blood compartment, although they do not independently distinguish organisms within brain parenchyma from those associated with the cerebral vasculature or other CNS-associated compartments.

### LVS-associated bacterial fluorescence is detected within resident glial populations

To localize LVS within brain tissue, mice were infected with fluorescently labeled bacteria and brain sections were examined by confocal microscopy. Fluorescent puncta corresponding to labeled LVS were observed in association with IBA1-positive microglia and GFAP-positive astrocytes in infected animals, whereas comparable bacterial fluorescence was not detected in sections from uninfected controls (Figure 1C and Supplemental Figure 1). High-resolution confocal imaging and orthogonal reconstructions of z-stacks demonstrated bacterial fluorescence within the apparent cellular boundaries of both glial populations, consistent with intracellular localization (Figure 1D).

These observations extend the findings from viable bacterial recovery by identifying resident glial populations associated with bacterial signal following peripheral infection. Importantly, although the imaging findings support intracellular localization of labeled bacteria, they do not independently establish bacterial viability or replication within microglia or astrocytes.

### Peripheral LVS infection alters the composition of brain-associated immune cell populations

To determine whether bacterial dissemination was accompanied by changes in CNS-associated cellular populations, leukocyte-enriched cell suspensions were prepared from perfused brains and analyzed by flow cytometry (Figure 1E). In uninfected animals, recovered brain-associated immune populations were predominantly composed of CD45-intermediate, CD11b-positive microglia exhibiting relatively low IBA1 expression, consistent with resting microglia, with comparatively few cells displaying an IBA1-high reactive phenotype or markers associated with infiltrating peripheral leukocytes.

Following LVS infection, the proportion of microglia exhibiting an IBA1-high reactive phenotype increased, accompanied by a corresponding reduction in the IBA1-low resting microglial population. Infection was also associated with an increased representation of CD45-high, CD11b-positive, IBA1-positive cells consistent with infiltrating peripheral myeloid populations. In contrast, the proportion of recovered oligodendrocytes was modestly reduced. Together, these findings indicate that peripheral LVS infection is accompanied by changes in the cellular composition of perfused brain preparations, including an increased representation of activated-phenotype microglia and peripheral myeloid cells.

### Peripheral macrophages represent the predominant LVS-positive population recovered from infected brains

To identify the cellular populations associated with *F. tularensis* LVS following peripheral infection, leukocyte-enriched suspensions were isolated 3 days post inoculation (dpi) from perfused brains and analyzed by flow cytometry. Cells exhibiting LVS-associated fluorescence were classified into peripheral macrophage, microglial, astrocyte, lymphocyte, and other neural cell populations using the established gating strategy (Figure 2A and Supplemental Figure 2). Among LVS-positive cells, peripheral macrophages represented the predominant population, accounting for approximately 85% of recovered LVS-positive events (Figure 2A). In contrast, resident neural populations collectively accounted for a substantially smaller proportion of LVS-associated cells. These findings demonstrate that bacterial fluorescence within brain-associated cellular preparations was preferentially associated with peripheral macrophages rather than resident glial populations.

**Figure 2.**
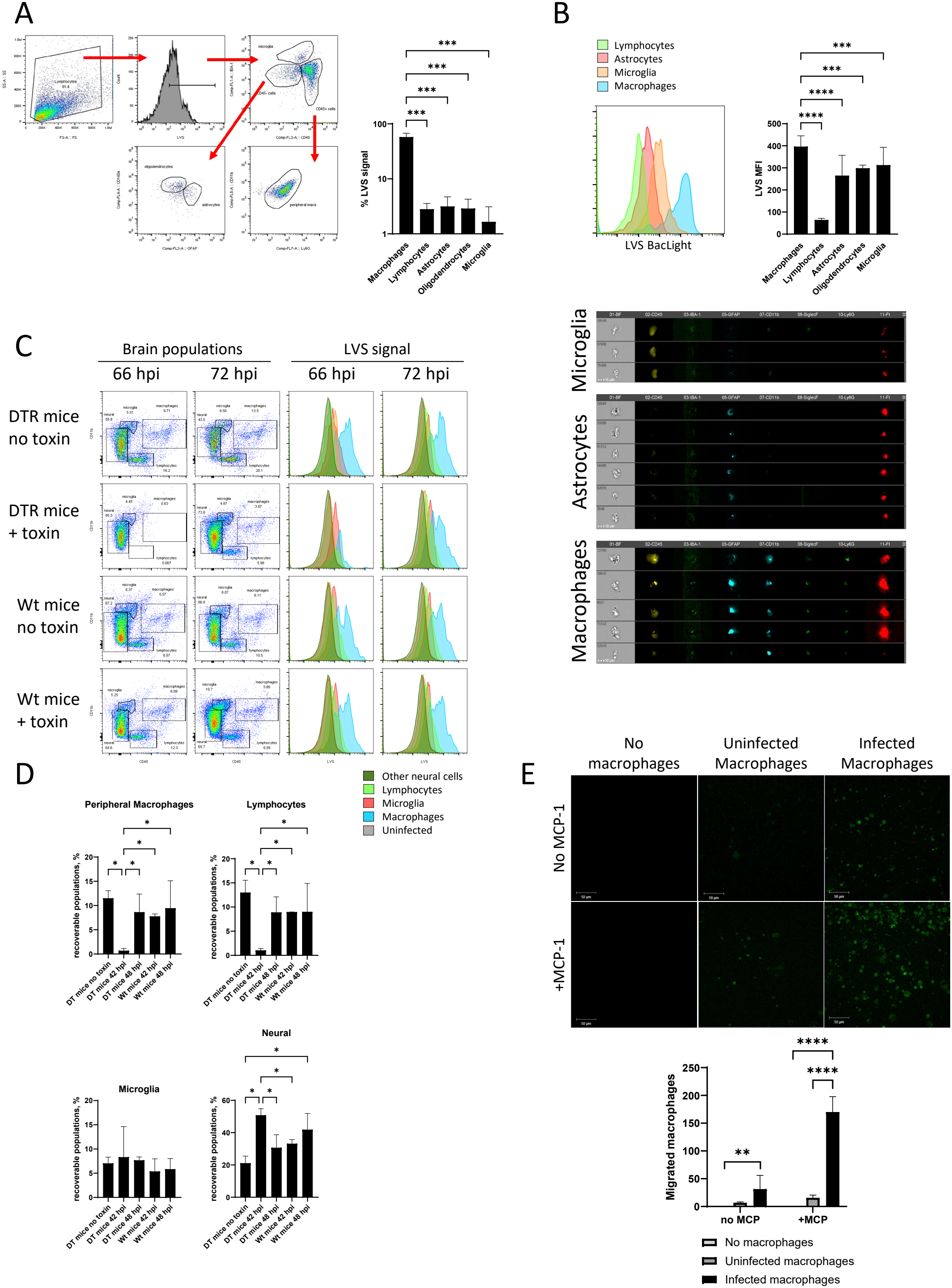
Immune cell subsets in the brain after LVS neuroinvasion. A) Leukocytes were isolated by Percoll density gradient from perfused animals. Immune cell subsets carrying *F. tularensis* after peripheral inoculation were quantified by flow cytometry. Bars represent geometric mean ± SD, ***p-value <0.001 by one-way ANOVA followed by Holm-Šídák multiple comparison test, n=5. B) LVS fluorescent signal (MFI) of immune cell subsets in the brain after LVS neuroinvasion. Bars represent mean ± SD, ***p <0.001, ****p<0.0005 by mixed-effects model followed by Holm-Šídák multiple comparison test, n=5-10. Representative imaging flow cytometry demonstrating LVS signal (red) in microglia, astrocytes, and peripheral macrophages. C) Macrophage depletion prevents LVS translocation. CD11b-DTR and wild type mice were administered DT 24 hours prior to intradermal LVS inoculation and again 24 hpi. Leukocytes were isolated by Percoll density gradient from perfused animals and analyzed by flow cytometry. Representative flow plots 66 and 72 hpi showing recoverable cell populations in the brain and LVS fluorescence they contain. D) Quantification of recoverable cell populations from the brain of CD11b-DTR and wild type mice administered DT. Bars represent mean ± SD, *p-value <0.05 by mixed-effects model followed by Holm-Šídák multiple comparison test, n=3-4. E) *In vitro* transwell migration of macrophages across brain endothelial cell layer. CD11b+ splenocytes were isolated using magnetic microbeads and stained with DiO for visualization. Infected and uninfected macrophages were added to transwell cultures in the presence or absence of 100ng/mL MCP-1. The lower chamber was imaged after 24 hours and number of migratory cells quantified. Images show representative wells. Bars represent mean ± SD. **p < 0.01, ****p<0.0005 by two-way ANOVA followed by Holm-Šídák multiple comparison test, n=3-4.

To further characterize the distribution of bacterial signal, we quantified LVS-associated mean fluorescence intensity (MFI) across the identified cellular populations. Peripheral macrophages exhibited greater bacterial fluorescence intensity than microglia, astrocytes, or other analyzed populations (Figure 2B). Representative imaging flow cytometry similarly demonstrated prominent LVS-associated fluorescence within peripheral macrophages compared with resident glial populations. Together, these findings indicate that peripheral macrophages constitute the principal LVS-associated cellular population recovered from perfused brains 3 dpi.

### Depletion of CD11b-expressing myeloid cells reduces brain-associated LVS signal during early infection

The predominance of bacterial signal within peripheral macrophages, together with their established capacity for intracellular bacterial carriage, prompted us to investigate whether peripheral myeloid cells contribute to CNS bacterial entry. Diphtheria toxin (DT) administration to CD11b-DTR transgenic mice enables depletion of CD11b-expressing cell populations in the periphery. Mice received DT 24 hours before LVS inoculation and again 24 hpi and brain-associated cellular populations and bacterial fluorescence were evaluated at 66 and 72 hpi (Figure 2C and 2D). In the absence of DT treatment, infected CD11b-DTR mice exhibited brain-associated cellular distributions and LVS fluorescence profiles comparable to those observed in wild type controls. In contrast, DT-treated CD11b-DTR mice exhibited a pronounced reduction in peripheral macrophages recovered from perfused brains at 66 hpi (Figure 2C and 2D). This reduction was accompanied by decreased representation of peripheral lymphocyte populations, whereas resident neural populations remained comparatively preserved. Importantly, the reduction in recovered peripheral myeloid cells coincided with a marked decrease in detectable LVS-associated fluorescence within brain preparations. Conversely, DT administration to wild type animals did not produce the marked reduction in brain-associated peripheral myeloid populations observed in DT-treated CD11b-DTR mice. By 72 hpi, peripheral myeloid populations were again detectable in brain preparations from DT-treated CD11b-DTR mice, accompanied by a corresponding reappearance of LVS-associated fluorescence. These temporal changes suggest an association between the availability of peripheral myeloid populations and the presence of brain-associated bacterial signal. Collectively, these findings support an important contribution of CD11b-expressing myeloid cells to CNS-associated LVS dissemination during early infection. However, because CD11b-directed depletion can affect multiple myeloid populations and potentially alter systemic bacterial distribution, these experiments do not independently establish that macrophages are the exclusive cellular vehicle for bacterial entry into the CNS.

### LVS infection enhances macrophage migration across a brain endothelial monolayer

To determine whether LVS infection influences macrophage migration across brain endothelial cells, we established an *in vitro* Transwell system using bEnd.3 brain microvascular endothelial cells. Endothelial monolayer formation was assessed by transendothelial electrical resistance (TEER) and barrier integrity was further evaluated following treatment with the glycogen synthase kinase-3 (GSK-3) inhibitor BIO (Supplemental Figure 3). CD11b-positive splenic cells were isolated and either left uninfected or infected with LVS before placement in the upper Transwell chamber. Cellular migration across the endothelial monolayer was subsequently evaluated in the absence or presence of monocyte chemoattractant protein-1 (MCP-1/CCL2) in the lower chamber (Figure 2E). Under basal conditions, relatively few uninfected macrophages migrated across the endothelial monolayer. In contrast, LVS-infected macrophages exhibited five times increased transendothelial migration compared with uninfected cells. The addition of MCP-1 to the lower chamber further doubled the migration of infected macrophages, resulting in 10 times more infected macrophages migrating than uninfected macrophages. These findings indicate that LVS infection is associated with increased macrophage migration across brain endothelial monolayers and that chemokine-directed migration can further augment this response. Together with the predominance of high-MFI, LVS-positive macrophages recovered from infected brains and the reduction in brain-associated bacterial fluorescence following myeloid cell depletion, these results provide complementary evidence supporting macrophage-associated trafficking as a potential mechanism of *F. tularensis* CNS entry.

### LVS infection is associated with increased neuroinflammatory responses

To determine whether *F. tularensis* LVS infection engages inflammasome-associated pathways in CNS-resident immune cells, cultured microglia were infected with LVS and examined for the intracellular distribution of absent in melanoma 2 (AIM2) and apoptosis-associated speck-like protein containing a CARD (ASC). These components of the inflammasome associate to activate caspase-1 inducing IL-1β activation. Immunofluorescence analysis revealed distinct patterns of AIM2 and ASC distributed throughout microglial cells with limited overlap between AIM2 and ASC signals (Figure 3A). Following LVS infection, microglia exhibited more prominent regions of overlapping AIM2 and ASC fluorescence, as visualized at both 20× and 63× magnification (yellow signal). Infection was also associated with morphological changes, including a less ramified cellular appearance compared with uninfected controls. These observations demonstrate infection-associated changes in the subcellular distribution of AIM2 and ASC that are consistent with inflammasome-related protein organization. However, colocalization alone does not establish functional AIM2 inflammasome activation.

**Figure 3.**
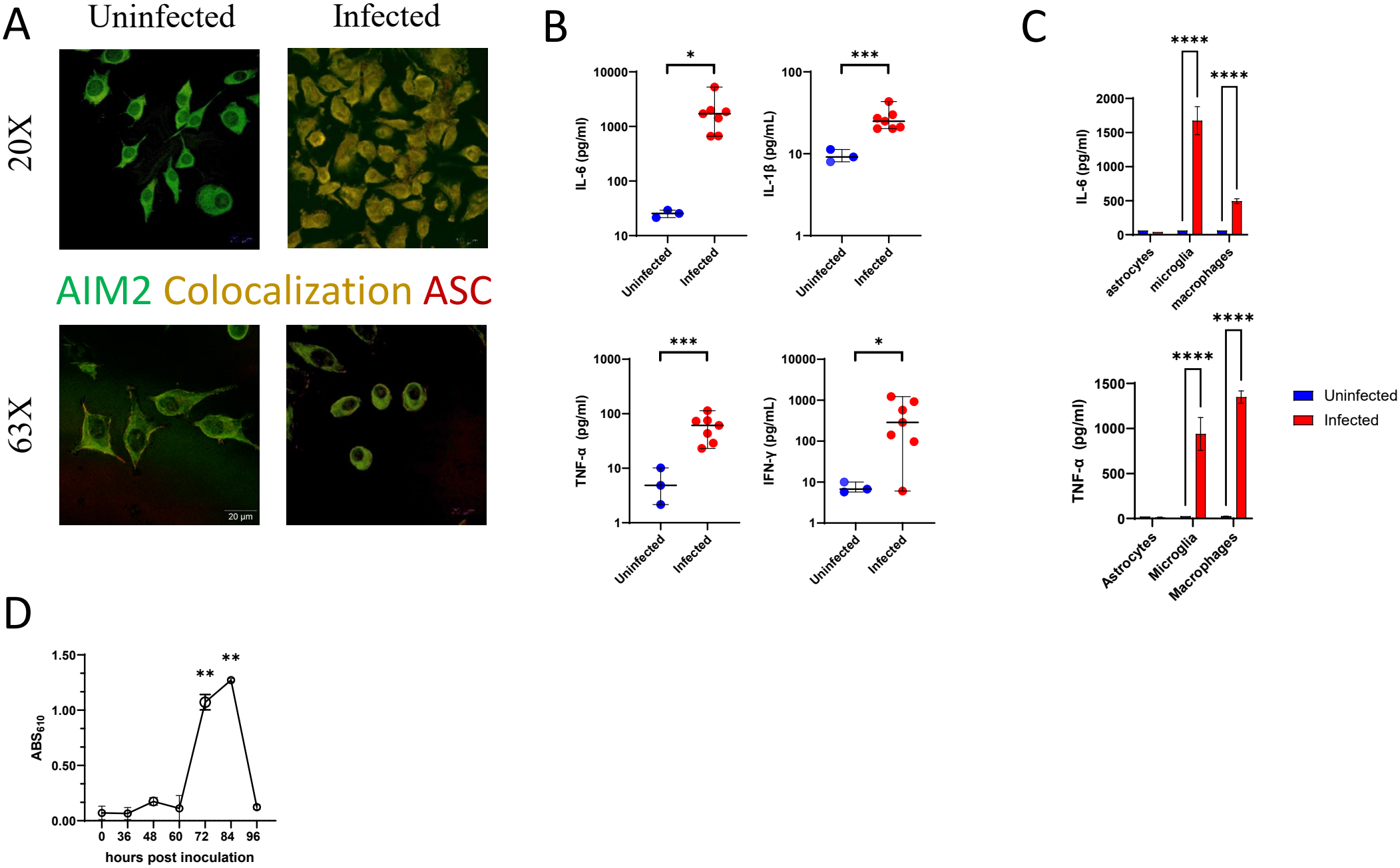
LVS translocation into the brain is associated with neuroinflammation. A) LVS infection of microglia *in vitro* triggers inflammasome assembly. Infected and uninfected microglia were fixed, permeabilized, and stain for the inflammasome components AIM2 (green) and ASC (red). AIM2 and ASC were distinctly separated in uninfected microglia. Following infection, AIM2 and ASC initiate formation of the inflammasome observed as yellow overlap of green and red. B) Inflammatory cytokines produced in the mouse brain after LVS infection. Brains were extracted from perfused mice and homogenized. The concentration of cytokines in cell supernatants was determined by multiplex ELISA to represent extracellular cytokines present in the brain. Although presented individually for scale, cytokines were collectively analyzed for statistics. Graphs present cytokine levels from individual mice and the median ± 95% confidence interval. *p < 0.05, ***p <0.001 by multiple unpaired t tests followed by Benjamini, Krieger and Yekutieli two-stage false discovery rate (FDR) with Q=5, n=3-8. C) Macrophages and microglia produce IL-6 and TNF-α *in vitro* following infection with LVS. Data presented as mean ± SD. ****p < 0.0001 by two-way ANOVA followed by Holm-Sidak multiple-comparison test, n=3. D) Neuroinflammation is associated with blood-brain barrier damage. At various times after inoculation, animals were injected with Evan’s blue dye i.v. 15 minutes later, animals were perfused with PBS to flush residual dye out of the vasculature. Brains were extracted, homogenized and measured for the level of Evan’s blue in the parenchyma by OD_610_ absorbance. **p < 0.01 by two-tailed one sample t test versus 0, n=3.

### Peripheral LVS infection increases inflammatory cytokine concentrations in perfused brain tissue

To characterize the inflammatory response accompanying CNS-associated bacterial dissemination, cytokine concentrations were measured in homogenates prepared from perfused brains of infected and uninfected mice using a multiplex bead-based immunoassay (Supplemental Figure 3A). Peripheral LVS infection was associated with increased concentrations of several inflammatory mediators in brain homogenates, including IL-1β, IL-6, IFN-γ, and TNF-α (Figure 3B). These cytokines exhibited infection-associated increases relative to uninfected controls, indicating that peripheral infection was accompanied by a measurable inflammatory response within the brain-associated compartment. Cytokines were not globally increased as we observed no increase in IL-12p70 or IL-22 (Supplemental Figure 3B). The detection of multiple inflammatory mediators suggests that the response to peripheral LVS infection involves several inflammatory signaling pathways rather than an isolated change in a single cytokine. However, because cytokine concentrations were measured in whole-brain homogenates, these experiments do not distinguish production by resident glial cells from contributions by infiltrating peripheral leukocytes or vascular-associated populations.

### LVS infection induces inflammatory cytokine responses in glial and macrophage culture systems

To further investigate the cellular contributions to infection-associated inflammatory signaling, astrocytes, microglia, and macrophages were exposed to LVS *in vitro* and cytokine production was subsequently evaluated in culture supernatants. LVS exposure was associated with increased inflammatory cytokine production in cultures containing macrophages and microglia (Figure 3C). These observations support the involvement of resident glial and peripheral myeloid populations in infection-associated inflammatory signaling.

To determine whether LVS infection was associated with alterations in BBB integrity, vascular permeability was assessed by measuring Evans blue dye leakage into brain tissue. Evans blue accumulation remained near baseline during the early stages of infection, followed by a marked increase at 72 hpi that persisted through 84 hpi. By 96 hours, dye accumulation had declined substantially toward baseline levels. These findings demonstrate a transient increase in BBB permeability during the later stages of acute LVS infection. Notably, the delayed increase in Evans blue extravasation relative to the initial detection of viable bacteria in perfused brain tissue suggests that substantial BBB disruption is not necessarily required for initial CNS bacterial entry. Instead, infection-associated inflammatory signaling may subsequently compromise neurovascular integrity, potentially facilitating additional bacterial dissemination and immune cell recruitment into CNS-associated compartments (6,24).

### LVS-associated bacterial fluorescence is detected across hippocampal regions

To investigate the anatomical distribution of *F. tularensis* LVS within brain regions involved in learning, memory, and behavioral regulation, hippocampal sections were examined following peripheral infection. Confocal microscopy identified LVS-associated fluorescence within the dentate gyrus (DG), cornu ammonis 1 (CA1), and cornu ammonis 3 (CA3) regions of the hippocampus at 72 hpi (Figure 4A). Bacterial fluorescence was observed in proximity to neuronal structures and IBA1-positive microglia, indicating that infection-associated bacterial signal was distributed across multiple hippocampal subfields. To determine whether age influenced hippocampal bacterial localization, mice were infected at 6, 8, or 12 weeks of age and bacterial fluorescence was quantified within defined imaging fields. Across the hippocampal regions examined, mice infected at 6 weeks exhibited the greatest number of LVS-associated fluorescent puncta, whereas lower counts were observed in mice infected at 8 and 12 weeks (Figure 4A). The magnitude of this difference varied among hippocampal subfields, with particularly pronounced age-associated differences observed in the CA3 and dentate gyrus regions.

**Figure 4.**
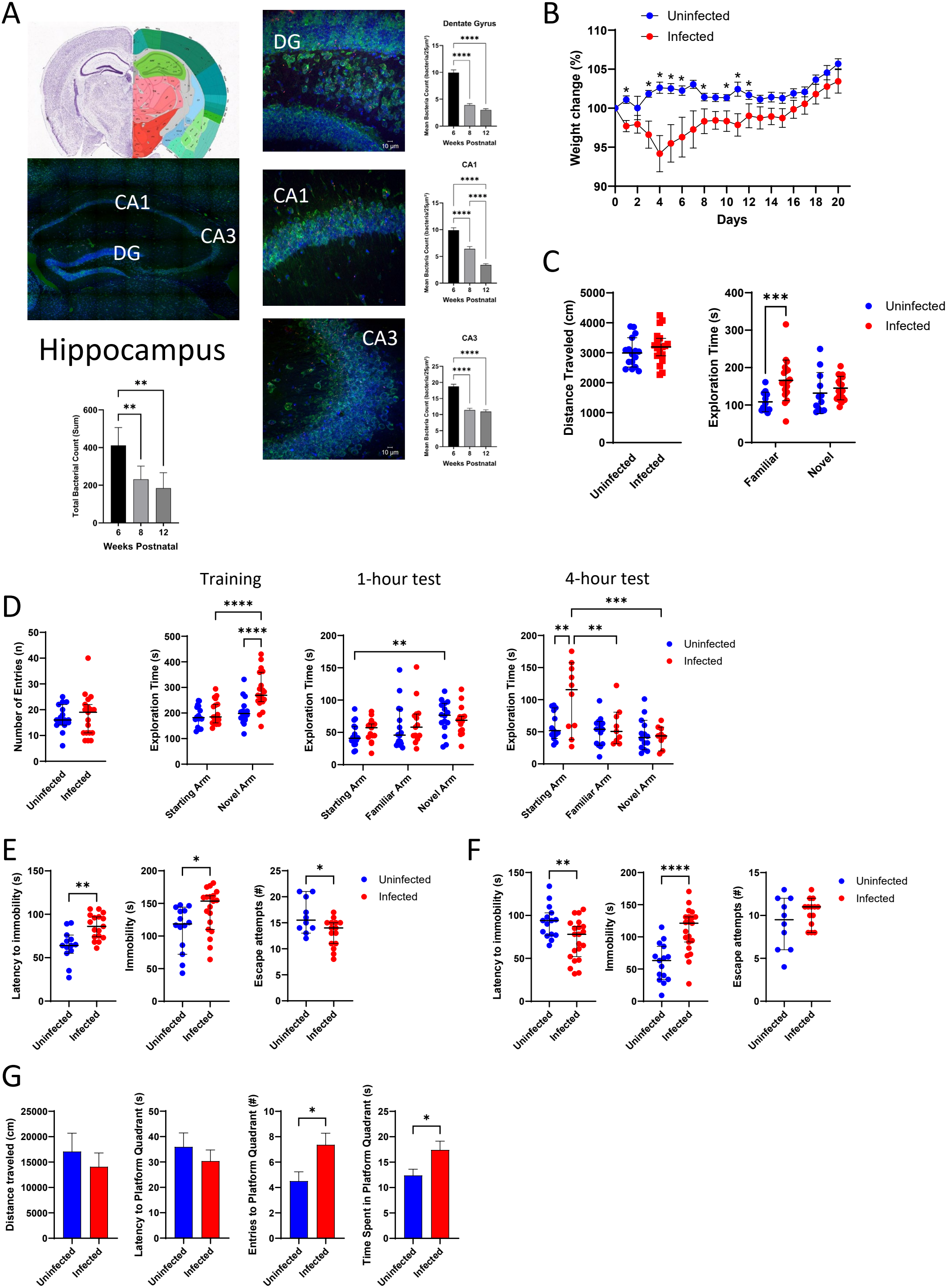
LVS-infection and subsequent inflammation alters affective behaviors. A) Mouse brain hippocampal section from the Allen Brain Atlas compared with annotated Nissel staining highlighting regions of the hippocampus. High-resolution confocal microscopy reveals bacterial fluorescence in Dentate gyrus (DG), Cornu Ammonis 1 (CA1), Cornu Ammonis 3 (CA3) subregions of the hippocampus. Neuronal structures are labeled with Neurotrace (blue) and microglial cells with IBA-1 (green). Quantification of bacterial fluorescence puncta in each subregion and the overall hippocampus in slices from 6, 8, and 12 week old mice at the time of inoculation. Bars represent mean puncta count ± SD. **p < 0.01, ***p < 0.001 by multiple t test, n=3. B) Weight change of behavior cohorts. Infected and uninfected mice were weighed at the same time every day after inoculation. Data is presented as mean ± SE. *p < 0.01 by mixed-effects model followed by Holm-Šídák multiple comparison test, n=20. C) Novel object recognition test shows distant traveled of uninfected and infected animals and exploration time of familiar and novel objects. Data is presented as distance or time for individual mice with the median ± 95% confidence interval. ***p < 0.001 by two-way ANOVA followed by Fisher’s least significant difference test, n=16-19. D) Y-Maze test outcomes in uninfected and infected mouse cohorts reveals no significant differences in the number of entries or 1 hour post-training test but significant differences during the 4 hour post-training test. Data is presented as number of entries or time of individual mice with the median ± 95% confidence interval. **p < 0.01, ***p <0.001, ****p<0.0005 by mixed effects analysis followed by Holm-Šídák multiple comparison test, n=19. E) Forced swim test outcomes in uninfected and infected mouse cohorts reveal differences in latency to immobility, immobility time and escape attempts. Data is presented as number of escape attempts or time of individual mice with the median ± 95% confidence interval. *p < 0.05, **p < 0.01 by Welch’s t test, n=10-15. F) Tail suspension test outcomes in uninfected and infected mouse cohorts reveal differences in latency to immobility and immobility time. Data is presented as number of escape attempts or time of individual mice with the median ± 95% confidence interval. **p < 0.01, ****p<0.0005 by Welch’s t test, n=16-22. G) Morris water maze performance of uninfected and infected mouse cohorts shows persistent responses of infected animals for the target quadrant. Data is presented as the mean ± SE. *p < 0.05 by Welch’s t test, n=20-24.

When bacterial fluorescence counts were combined across the hippocampal regions examined, 6-week-old mice exhibited significantly greater bacterial signal than mice infected at 8 or 12 weeks. These findings indicate that hippocampal LVS-associated fluorescence varies with age at the time of infection, suggesting that developmental or age-dependent host factors may influence bacterial localization or persistence within CNS-associated compartments (25). Because these measurements were derived from fluorescent puncta rather than viable bacterial recovery from isolated hippocampal regions, they represent relative differences in bacterial-associated signal and do not independently establish regional bacterial viability or replication. Based on the greater hippocampal bacterial fluorescence observed in younger animals, subsequent behavioral experiments were conducted using mice infected at 6 weeks of age.

### Prior LVS infection is associated with altered exploratory behavior without consistent recognition-memory impairment

To determine whether peripheral LVS infection was associated with behavioral alterations, 6 week old mice were infected with LVS or administered PBS and allowed to recover for 10 days before behavioral testing to avoid confounding sickness behavior. During infection, LVS-infected animals exhibited clinical manifestations of systemic disease, including decreased body weight and activity. By the behavioral testing period, infected animals had regained weight and no longer exhibited overt clinical signs of illness (Figure 4B). Behavioral assessments were subsequently performed using novel object recognition, Y-maze, forced-swim, tail-suspension, and Morris water maze paradigms. Separate cohorts were used for the different behavioral assessments, except for animals evaluated sequentially using forced-swim and tail-suspension testing (Supplemental Figure 4).

Across the behavioral experiments, recovered LVS-infected mice did not exhibit reduction in gross locomotor activity relative to uninfected controls suggesting that the behavioral differences detected following infection were not accompanied by generalized motor impairment. To investigate whether prior LVS infection influenced recognition-related behavior, recovered animals were evaluated using the novel object recognition (NOR) paradigm (21). Recovered LVS-infected animals spent significantly more time exploring a familiar object than uninfected animals, despite the introduction of a novel object into the environment (Figure 4C). To further assess exploratory behavior and spatial recognition, recovered mice were evaluated using the Y-maze paradigm. During the initial training period, the number of arm entries did not differ significantly between infected and uninfected animals, providing additional evidence that prior infection did not produce substantial locomotor impairment (Figure 4D). During subsequent testing, differences emerged in the distribution of time spent exploring individual maze arms. At the 1-hour testing interval, uninfected animals preferentially explored the previously inaccessible novel arm, whereas this preference was not statistically significant among recovered LVS-infected animals. However, at the 4-hour testing interval, recovered LVS-infected animals spent a greater proportion of time within the starting arm rather than exploring the now familiar second arm or the novel third arm of the maze compared with uninfected controls, suggesting altered patterns of spatial exploration. Together, these findings indicate that prior LVS infection was associated with changes in exploratory preference during Y-maze testing.

### Recovered LVS-infected mice exhibit altered behavioral responses during forced-swim and tail-suspension testing

To determine whether prior LVS infection influenced behavioral responses to inescapable stress, animals were evaluated using forced-swim and tail-suspension paradigms. During forced-swim testing, recovered LVS-infected mice exhibited a longer latency to immobility compared with uninfected controls (Figure 4E). However, infected animals subsequently displayed greater total immobility and fewer escape attempts during the testing period. These findings indicate that prior infection altered both the initiation and duration of immobility during exposure to an inescapable stressor. These same animals were subsequently assessed using the tail-suspension test. In contrast to the forced-swim findings, recovered LVS-infected mice exhibited a shorter latency to immobility during tail suspension, accompanied by the same increase in total immobility relative to uninfected animals (Figure 4F). Thus, although the direction of the latency response differed between the two paradigms, both tests demonstrated increased total immobility among recovered LVS-infected animals. These findings indicate that prior LVS infection was associated with persistent alterations in behavioral responses to inescapable stress. Because the same animals underwent both paradigms, the potential influence of prior forced-swim exposure on subsequent tail-suspension performance cannot be excluded.

### Prior LVS infection does not produce generalized spatial-learning impairment but alters target-quadrant exploration

To investigate whether prior LVS infection influenced spatial learning and memory, animals were evaluated using the Morris water maze (20). Infected and uninfected animals exhibited comparable swimming distances and platform acquisition performance, indicating that prior infection did not produce a generalized deficit in locomotor function or the ability to learn the platform location (Figure 4G). During subsequent testing, no significant difference was detected in latency to reach the target platform region between infected and uninfected animals. However, recovered LVS-infected mice spent significantly more time within the target quadrant during the first testing session. Infected animals also exhibited an increased number of entries into the target quadrant compared with uninfected controls. These findings indicate that prior infection altered target-directed exploration without producing a detectable impairment in platform acquisition. The increased time spent within the target quadrant and greater frequency of target-quadrant entries are consistent with altered search behavior following infection. Collectively, these experiments demonstrate that peripheral LVS infection is associated with selective behavioral alterations following recovery from disease. Although recognition and spatial-learning performance were largely preserved or exhibited task-dependent differences, recovered LVS-infected mice consistently demonstrated increased total immobility during forced-swim and tail-suspension testing. These findings suggest that the consequences of prior infection may be more apparent in behavioral responses to stressful conditions than in generalized learning or locomotor performance, though an element of persistence in familiar objects or locations cannot be excluded.

## Discussion

The present study demonstrates that peripheral infection with *Francisella tularensis* live vaccine strain (LVS) is associated with bacterial dissemination to the central nervous system (CNS), recruitment of peripheral immune cells, and inflammatory responses involving resident glial populations. By integrating viable bacterial recovery, cellular imaging, myeloid-cell depletion, endothelial migration assays, and behavioral analyses, our findings provide evidence supporting a role for infected macrophages in facilitating bacterial access to the CNS. Importantly, bacterial localization within brain-associated cellular populations coincided with inflammatory cytokine production, inflammasome-associated responses, and regional bacterial accumulation within the hippocampus. These findings were accompanied by alterations in stress-related behavioral responses following recovery from acute systemic infection. Collectively, these observations extend our understanding of *F. tularensis* pathogenesis beyond peripheral tissues and identify macrophage-associated neuroinvasion as a potential mechanism linking systemic intracellular bacterial infection with CNS inflammation and subsequent behavioral changes (5,6).

Although neurological complications of tularemia have been documented clinically, the mechanisms underlying CNS involvement remain poorly characterized. Previous investigations of *F. tularensis* pathogenesis have largely focused on bacterial survival within peripheral phagocytic cells, dissemination to reticuloendothelial organs, and the inflammatory responses associated with systemic disease. The ability of *F. tularensis* to survive and replicate within macrophages is central to its pathogenic strategy, allowing the organism to evade intracellular antimicrobial defenses and establish infection in multiple tissues (2,26). In the present study, viable LVS was recovered from perfused brain homogenates following peripheral inoculation, with detectable bacterial burdens emerging during the early stages of systemic dissemination and subsequently declining. These observations indicate that peripheral infection can result in the presence of viable bacteria within the brain-associated compartment. Although perfusion substantially reduces contamination from circulating organisms, bacterial recovery alone cannot establish localization exclusively within the brain parenchyma. Nevertheless, the complementary identification of bacterial fluorescence associated with CNS cellular populations provides additional evidence that *F. tularensis* can reach neural tissues following peripheral infection. Together, these findings support the concept that CNS involvement may represent an underexplored component of systemic tularemia pathogenesis rather than a phenomenon restricted to clinically recognized meningitis.

A central finding of this study is the prominent association between peripheral macrophages and brain-associated bacterial signal. Among the cellular populations recovered from infected brains, infiltrating macrophages represented the largest proportion of LVS-positive cells and exhibited the greatest bacterial fluorescence intensity. This distribution is consistent with the established intracellular lifestyle of *F. tularensis* and suggests that peripheral myeloid populations may contribute substantially to bacterial dissemination into CNS-associated compartments. Several neuroinvasive pathogens exploit infected leukocytes to cross the blood-brain barrier (BBB), a process commonly referred to as Trojan-horse neuroinvasion. This mechanism has been described in the broader context of bacterial and other microbial CNS infections, in which infected immune cells can provide a protected vehicle for pathogen transport across the neurovascular interface (6,27). Our findings suggest that a comparable mechanism may contribute to *F. tularensis* CNS entry.

The importance of peripheral myeloid cells was further supported by experiments using CD11b-DTR mice. Depletion of CD11b-expressing cells was associated with a marked reduction in brain-associated bacterial fluorescence and recoverable viable organisms during the early phase of infection. The subsequent reappearance of peripheral myeloid populations coincided with renewed detection of bacterial signal, supporting an association between the availability of these cells and CNS bacterial burden. Complementary endothelial migration experiments demonstrated increased transendothelial movement of LVS-infected macrophages relative to uninfected cells, with additional migration observed in the presence of the chemokine MCP-1/CCL2 (28,29). Together, these findings provide convergent evidence that infected myeloid cells can facilitate bacterial transport across a neurovascular endothelial barrier. However, CD11b-directed depletion affects multiple myeloid populations and may alter systemic bacterial dissemination or inflammatory signaling independently of CNS trafficking. Similarly, endothelial migration in vitro does not establish that identical processes occur across an intact BBB in vivo. Thus, although the combined findings strongly implicate macrophage-associated trafficking, they do not exclude contributions from direct endothelial invasion, inflammatory barrier disruption, or other routes of CNS entry.

The potential involvement of chemokine-directed macrophage migration is particularly relevant to the neuroinflammatory environment established during systemic infection. CCL2 is an important regulator of monocyte recruitment and trafficking under inflammatory conditions, including within the CNS (28,29). Increased migration of infected macrophages toward MCP-1 in our endothelial model suggests that inflammatory chemokine gradients may facilitate the recruitment of bacteria-bearing peripheral cells to the neurovascular interface. This raises the possibility of a reinforcing relationship between peripheral infection, CNS inflammatory signaling, and subsequent cellular recruitment. In such a model, initial bacterial access or systemic inflammatory activation could promote chemokine production, facilitating additional myeloid-cell trafficking and potentially increasing CNS exposure to intracellular bacteria. Although this mechanism remains to be demonstrated directly in vivo, it provides a biologically plausible framework for understanding how peripheral infection could progressively engage CNS immune pathways. The observed increase in BBB permeability during later stages of infection further suggests that neurovascular integrity may become compromised as inflammatory responses develop. Importantly, the timing of this permeability change relative to initial bacterial recovery indicates that barrier disruption may contribute to subsequent dissemination or amplification rather than necessarily initiating CNS entry.

Beyond bacterial transport, our findings indicate that peripheral *F. tularensis* infection is associated with a multicellular neuroimmune response. Confocal imaging identified bacterial fluorescence associated with IBA1-positive microglia and GFAP-positive astrocytes, while flow cytometric analyses demonstrated changes in resident and infiltrating brain-associated cellular populations. In particular, infection was associated with an increased proportion of microglia displaying an activated phenotype and an accumulation of peripheral macrophages. These observations suggest that CNS bacterial localization is accompanied by alterations in the local immune environment involving both resident glial populations and recruited peripheral cells. Microglia serve as principal innate immune sentinels within the CNS and respond to microbial stimuli through pathogen recognition, inflammatory mediator production, and interactions with surrounding neural and immune cells (30). Astrocytes similarly contribute to inflammatory regulation, neurovascular homeostasis, and communication between immune and neuronal compartments (7,8). The identification of bacterial signal in association with both populations therefore suggests that *F. tularensis* may engage multiple components of the CNS innate immune network (31,32). Although orthogonal confocal reconstructions support intracellular localization of bacterial fluorescence, these observations do not independently establish viable bacterial replication within each glial population. Nevertheless, the cellular distribution of bacterial signal, together with the accompanying inflammatory responses, supports the possibility that interactions between bacteria and resident glial cells contribute to the neuroinflammatory environment observed during infection.

Consistent with this interpretation, peripheral LVS infection was associated with increased concentrations of inflammatory mediators in perfused brain tissue, including IL-1β, IL-6, IFN-γ, and TNF-α. These cytokines participate in antimicrobial defense but can also influence neurovascular function, glial activation, and neuronal homeostasis when inflammatory signaling becomes excessive or sustained. IL-1β is particularly relevant because of its involvement in innate immune amplification and its capacity to influence CNS inflammatory responses (33). IL-6 contributes to communication between innate and adaptive immune pathways and can affect neuronal and glial function, whereas TNF-α and IFN-γ regulate antimicrobial responses and inflammatory activation (34,35). The simultaneous elevation of these mediators suggests that CNS involvement during *F. tularensis* infection is associated with a coordinated inflammatory response rather than isolated activation of a single cytokine pathway (36). However, cytokines measured in whole-brain homogenates may originate from resident glial cells, infiltrating leukocytes, vascular-associated populations, or combinations of these sources. Accordingly, these findings establish an infection-associated inflammatory environment but do not definitively identify the cellular origin of individual mediators.

The inflammatory responses observed in the CNS are consistent with the established importance of cytosolic innate immune recognition during *F. tularensis* infection. Previous studies demonstrated that AIM2 is a critical component of host recognition of intracellular *Francisella*, promoting inflammasome assembly and caspase-1-dependent inflammatory responses (9,10,37,38). In the present study, increased colocalization of AIM2 and the adaptor protein ASC was observed in infected microglial cultures, providing evidence consistent with infection-associated inflammasome organization (11). These findings suggest that CNS-resident immune cells may engage innate sensing pathways similar to those previously characterized in peripheral immune populations. Nevertheless, AIM2-ASC colocalization does not independently establish functional inflammasome activation, which would require complementary evidence such as ASC speck formation, caspase-1 cleavage, mature IL-1β release, or genetic disruption of the pathway. Thus, the current observations identify AIM2-associated signaling as a plausible contributor to the neuroinflammatory response rather than demonstrating that AIM2 is required for CNS inflammation during infection.

An additional feature of the inflammatory response was its apparent regional heterogeneity. Analysis of brain sections revealed differences in IL-1β and IL-6 transcript abundance along the rostrocaudal axis, suggesting that infection-associated inflammatory responses may vary across anatomical regions. Such heterogeneity could reflect regional differences in vascular organization, immune-cell recruitment, resident glial populations, or local susceptibility to inflammatory signaling. Importantly, the distribution of inflammatory transcripts need not correspond directly to the distribution of viable bacteria, because soluble inflammatory mediators and activated immune cells can influence regions beyond the immediate site of microbial localization. These findings raise the possibility that CNS inflammation during systemic *F. tularensis* infection is spatially organized, with distinct anatomical compartments exhibiting different inflammatory profiles. However, the relatively broad tissue sections used for transcript analysis limit precise assignment of cytokine expression to individual neural structures. Higher-resolution spatial approaches will be required to determine whether specific inflammatory signatures correspond to bacterial localization, immune-cell infiltration, or regional neural vulnerability.

The hippocampus emerged as a particularly relevant region for examining potential consequences of CNS bacterial dissemination. Fluorescent bacterial signal was identified within the dentate gyrus and the CA1 and CA3 hippocampal subfields, demonstrating that infection-associated bacterial localization is not restricted to major vascular or meningeal compartments.

Differences in bacterial signal were also observed among animals infected at different ages, with younger mice exhibiting greater hippocampal bacterial fluorescence. These findings raise questions regarding age-associated differences in neurovascular function, innate immune maturation, and the capacity to restrict bacterial dissemination or promote clearance. Although the present experiments do not distinguish among these possibilities, the observed age dependence suggests that host developmental status may influence the extent of CNS involvement during systemic infection (39). Regional bacterial localization may also be relevant to neural function because hippocampal circuits are sensitive to inflammatory signaling and participate in learning, memory, and behavioral adaptation (31,40,41). Nevertheless, bacterial fluorescence within hippocampal regions should not be interpreted as direct evidence of neuronal infection or structural damage. Rather, these observations identify anatomical sites in which bacterial localization and neuroimmune responses could potentially influence neural activity.

The relationship between systemic inflammation and behavioral function has been extensively investigated in experimental models of infection and immune activation. Peripheral inflammatory responses can influence the CNS through circulating cytokines, neurovascular signaling, and immune-cell trafficking, producing changes in behavior even in the absence of direct neuronal infection (13,42). In the present study, mice evaluated following recovery from acute LVS infection exhibited alterations in behavioral responses to inescapable stress. Specifically, infected animals displayed changes in latency to immobility and total immobility during forced-swim and tail-suspension testing. These findings indicate that prior infection was associated with altered behavioral responses under stressful conditions despite the absence of detectable gross locomotor impairment. Importantly, immobility in these paradigms is influenced by behavioral strategy, activity, and physiological state and should not be interpreted as a direct measure of depression. The present findings are therefore more appropriately described as infection-associated alterations in stress-coping behavior rather than definitive evidence of a depressive phenotype.

The behavioral findings also suggest that the consequences of prior infection may differ across functional domains. Although some differences were observed during novel-object recognition and Y-maze testing, the overall evidence for persistent recognition or spatial-memory impairment was less consistent than the changes observed in stress-related behavioral paradigms. Similarly, Morris water maze testing did not reveal a generalized impairment in platform acquisition or gross locomotor performance, although infected animals exhibited differences in time spent within and entries into the target quadrant. These findings suggest that prior infection may influence behavioral strategies or responses to specific testing conditions without producing broad deficits in learning or memory. The increased target-quadrant exploration observed in some infected animals could reflect altered search persistence, but this interpretation remains speculative because similar outcomes may arise from differences in exploratory behavior, stress responsiveness, or task-specific motivation. Furthermore, the sequential administration of forced-swim and tail-suspension tests in one cohort introduces the possibility that prior stress exposure influenced subsequent performance. Thus, the behavioral data support selective alterations following infection but do not establish a uniform cognitive or affective phenotype.

A key unresolved question is whether these behavioral alterations result directly from CNS bacterial localization, the accompanying neuroinflammatory response, or broader physiological consequences of systemic infection. Although the recovery interval reduced the likelihood that overt acute illness accounted for the observed behavioral differences, normalization of body weight and gross activity does not necessarily indicate complete resolution of systemic or CNS inflammation. Moreover, the present study did not directly manipulate neuroinflammatory pathways during the recovery period or establish a relationship between inflammatory burden and behavioral performance within individual animals. Consequently, the findings demonstrate an association between prior infection and subsequent behavioral alterations but do not establish a causal relationship between hippocampal bacterial localization, glial activation, and behavioral outcomes. Future experiments that selectively modify macrophage recruitment, inflammasome signaling, or inflammatory cytokine activity will be important for determining whether these pathways contribute directly to the behavioral consequences of infection.

Several limitations should be considered when interpreting these findings. First, the use of LVS provides a tractable experimental model of *F. tularensis* infection but does not establish that fully virulent strains exhibit identical patterns of neuroinvasion or neuroinflammation. Second, although bacterial recovery from perfused brain homogenates and cellular imaging provide complementary evidence of CNS involvement, these approaches do not completely distinguish parenchymal infection from organisms associated with the neurovascular compartment. Third, fluorescence-based bacterial detection does not independently establish viability or replication within individual CNS cell populations. Fourth, the CD11b-DTR depletion model affects multiple myeloid populations, and changes in systemic infection or inflammatory responses may contribute to the observed reduction in brain-associated bacteria. The endothelial migration model also lacks several features of the intact neurovascular unit, including pericytes, astrocytic endfeet, physiological blood flow, and interactions with additional immune populations. Finally, the behavioral experiments were conducted in male mice, and the use of separate cohorts for different behavioral paradigms limits direct correlations between behavioral outcomes and individual measures of CNS inflammation (43,44). These considerations do not diminish the observed associations but identify important boundaries for mechanistic interpretation.

Future investigations should prioritize determining the relative contributions of infected leukocyte trafficking, endothelial invasion, and inflammatory barrier disruption to CNS bacterial entry. Cell-specific depletion or lineage-tracing approaches, combined with measurements of peripheral and CNS bacterial burdens, could help distinguish direct effects on neuroinvasion from changes in systemic infection. Similarly, higher-resolution imaging and spatial molecular analyses could clarify the relationship between bacterial localization, infiltrating immune cells, and resident glial activation. Functional interrogation of AIM2-associated signaling and downstream inflammatory mediators would establish whether these pathways are required for the neuroinflammatory response. Longitudinal studies incorporating both sexes, repeated measurements of CNS inflammation, and behavioral testing after defined recovery intervals would further clarify whether infection-associated neuroimmune changes persist and contribute to altered neural function. Together, these approaches could establish the causal relationships necessary to connect intracellular bacterial dissemination with longer-term neurological outcomes.

In conclusion, our findings identify CNS involvement as a component of peripheral *F. tularensis* LVS infection and provide convergent evidence implicating infected peripheral myeloid cells in bacterial access to brain-associated compartments. CNS bacterial localization was accompanied by changes in resident and infiltrating immune-cell populations, inflammatory cytokine responses, and AIM2-associated signaling, with bacterial fluorescence detected in hippocampal regions relevant to neural function. The observation of altered stress-coping behavior following recovery further suggests that the consequences of systemic infection may extend beyond the period of overt illness. Although the causal relationships among macrophage trafficking, neuroinflammation, and behavioral alterations remain to be established, these findings provide a framework for investigating how intracellular bacterial pathogens engage the neuroimmune axis and contribute to neurological consequences of systemic infection.

## Declarations

### Availability of data and materials

Authors will make data available upon request without reservation.

## Competing interests

Authors declare no competing interests.

## Funding

Grant support: UTS 365304, Charles Spencer (PI); NIH SC1AI148753, Charles Spencer (PI)

Equipment support: NIH U54MD007592, Robert Kirken (PI); NSF 1626587, Charles Spencer (PI); NIH C06OD032074, Michael Kenney (PI)

Personnel support: NIH R25GM069621, Renato Aguilera (PI); NIH T32GM144919, Renato Aguilera (PI); NIH T34GM145529, Renato Aguilera (PI); NIH R25GM049011, Rosa Maldonado (PI).

## Authors’ contributions

All authors directly generated data presented in this manuscript. MGRM, AT and CTS contributed to writing the manuscript. CTS obtained funding and oversaw the project scope.

## Acknowledgements

The authors acknowledge the Biomolecule Analysis and Omics Core and the Cellular Characterization and Biorepository Core at the University of Texas at El Paso, core facilities supported by NIH U54MD007592 and the Imaging and Behavioral Neuroscience core supported by NIH C06OD032074. The authors acknowledge Dr. Denise Monack for providing *F. tularensis* LVS strain. We thank Dr. Ian Mendez for his guidance in behavioral testing.

---

Supplemental Figure 1. A) Immunofluorescence microscopy of BacLight Red-labeled LVS-infected and uninfected brain sections reveal microglia and astrocyte infection. Perfused brains were frozen, sectioned, and stained for Iba-1 (top row, green), GFAP (bottom row, green), and Neurotrace (blue). B) Orthogonal projections of 3D z-stack images of infected brains verified that infecting LVS (red) was inside the cell membrane (green).

Supplemental Figure 2. Macrophage trafficking. A) Infection dose does not affect macrophage translocation or bacterial MFI. Leukocytes were isolated by Percoll density gradient from perfused animals inoculated with different cfu of LVS. Peripheral macrophages carrying BacLight-labeled LVS after peripheral inoculation were quantified by flow cytometry. Bars represent mean ± SD of frequency of invasive macrophages (black bars, left axis) or BacLight LVS MFI (grey bars, right axis), n=2. B) Gating strategy for imaging flow cytometry analysis of infected astrocytes, microglia and macrophages. C) TEER readings across bEnd.3 endothelial cell monolayer in transwell setup. 8.0 µm cell culture inserts were seeded bEnd.3 cells and allowed to proliferate until an electrical resistance of 400 ohms or 75 ohms/cm^2^, indicative of a complete monolayer. D) Immunofluorescence of the bEnd.3 monolayer on the transwell insert with and without the GSK3 inhibitor BIO. Following establishment of the monolayer, the filter was removed from the support structure and stained DAPI (blue) and CD31 (green). The density of the cell monolayer was increased in the presence of BIO and the CD31 staining more complete indicating well established tight junctions between cells.

Supplemental Figure 3. LVS translocation into the brain parenchyma elicits neuroinflammation. A) Brains were extracted from perfused mice and homogenized. The concentration of cytokines in cell supernatants was determined by multiplex ELISA to represent extracellular cytokines present in the brain. Graphs present inner quartile and min-max range of cytokine levels from individual mice, n=14. B) Expression of IL-12p70 and IL-22 was induced in some, but not all, mice following neuroinvasion but these were not statistically significant. Although presented individually for scale, cytokines were collectively analyzed for statistics. Graphs present cytokine levels from individual mice and the population mean. Data was analyzed by multiple unpaired t tests followed by Benjamini, Krieger and Yekutieli two-stage false discovery rate (FDR) with Q=5, n=3-8.

Supplemental Figure 4. Experimental design for behavioral tests and mouse cohorts. This figure presents a flowchart illustrating the experimental design for behavioral assessments in mouse cohorts following bacterial infection or PBS treatment. Each mouse, after a recovery period of 10 days post-infection, was assigned to one of four distinct behavioral test scenarios: Morris Water Maze, Novel Object Recognition test, Y-Maze, or Tail Suspension Test followed by the Forced Swim Test. Created in BioRender. Tena, A. (2026) https://BioRender.com/68ancxc

## Notes

### Competing Interest Statement

The authors have declared no competing interest.

## References

1. Ellis J, Oyston PC, Green M, Titball RW. Tularemia. Clin Microbiol Rev. 2002;15(4):631–46. doi:10.1128/cmr.15.4.631-646.2002

2. Sjostedt A. Tularemia: History, Epidemiology, Pathogen Physiology, and Clinical Manifestations. Ann N Y Acad Sci. 2007;1105(1):1–29. doi:10.1196/annals.1409.009

3. Celli J, Zahrt TC. Mechanisms of Francisella tularensis intracellular pathogenesis. Cold Spring Harb Perspect Med. 2013;3(4):a010314. doi:10.1101/cshperspect.a010314

4. Hofinger DM, Cardona L, Mertz GJ, Davis LE. Tularemic meningitis in the United States. JAMA. 2009;66(4):523–7.

5. Kim KS. Mechanisms of microbial traversal of the blood-brain barrier. Nat Rev Microbiol. 2008;6(8):625–34. doi:10.1038/nrmicro1952

6. Spencer CT. The routes and mechanisms of microbial translocation to the central nervous system. Neurobiology of Infectious Diseases. 2025 Jan 1;83–111. doi:10.1016/B978-0-443-19130-5.00006-X

7. Colonna M, Butovsky O. Microglia Function in the Central Nervous System During Health and Neu rodegeneration. Annu Rev Immunol. 2017. doi:10.1146/annurev-immunol-051116-052358

8. Khakh BS, Sofroniew M V. Diversity of astrocyte functions and phenotypes in neural circuits. Nat Neurosci. 2015;18(7):942–52. doi:10.1038/nn.4043

9. Henry T, Brotcke A, Weiss DS, Thompson LJ, Monack DM. Type I interferon signaling is required for activation of the inflammasome during Francisella infection. Journal of Experimental Medicine. 2007;204(5):987–94. doi:10.1084/jem.20062665

10. Jones JW, Kayagaki N, Broz P, Henry T, Newton K, O’Rourke K, et al. Absent in melanoma 2 is required for innate immune recognition of Francisella tularensis. Proc Natl Acad Sci U S A. 2010 May 25;107(21):9771–6. doi:10.1073/PNAS.1003738107;WGROUP:STRING:PUBLICATION PubMed PMID: 20457908.

11. Kulkarni AA, Sajith AM, Duarte TT, Tena A, Spencer CT, Bowen JP. Design, synthesis, and screening of sulfonylurea-derived NLRP3 inflamm asome inhibitors. Medicinal Chemistry Research. 2020;29(1):126–35. doi:10.1007/s00044-019-02466-7

12. Anand K, Dhikav V. Hippocampus in health and disease: An overview. Ann Indian Acad Neurol. 2012;15(4):239. doi:10.4103/0972-2327.104323

13. Lara-Espinosa J V, Santana-Martínez RA, Maldonado PD, Zetter M, Becerril-Villanueva E, Pérez-Sánchez G, et al. Experimental Pulmonary Tuberculosis in the Absence of Detectable Brain Infection Induces Neuroinflammation and Behavioural Abnormalities in Male BALB/c Mice. Int J Mol Sci. 2020;21(24):9483. doi:10.3390/ijms21249483

14. Nih, Od, Oer, Olaw. GUIDE LABORATORY ANIMALS FOR THE CARE AND USE OF Eighth Edition Committee for the Update of the Guide for the Care and Use of Laboratory Animals Institute for Laboratory Animal Research Division on Earth and Life Studies [Internet]. 2011 [cited 2026 Dec 6]. Available from: http://www.nap.edu.

15. Duffield JS, Forbes SJ, Constandinou CM, Clay S, Partolina M, Vuthoori S, et al. Selective depletion of macrophages reveals distinct, opposing roles during liver injury and repair. J Clin Invest. 2005 Jan 3;115(1):56–65. doi:10.1172/JCI22675 PubMed PMID: 15630444.

16. Holland KM, Rosa SJ, Kristjansdottir K, Wolfgeher D, Franz BJ, Zarrella TM, et al. Differential growth of Francisella tularensis, which alters expression of virulence factors, dominant antigens, and surface-carbohydrate synthases, governs the apparent virulence of Ft schuS4 to immunized animals. Front Microbiol. 2017 Jun 22;8(JUN):255597. doi:10.3389/FMICB.2017.01158/ENDNOTE

17. Spencer CT, Ramos-Muniz MG, Silva V, Saenz S. Microbial Translocation of the Blood-Brain Barrier. Neuromethods. 2025;221:175–202. doi:10.1007/978-1-0716-4474-4_10/FIGURES/6

18. Srinivasan B, Kolli AR. Transepithelial/Transendothelial Electrical Resistance (TEER) to Measure the Integrity of Blood-Brain Barrier. Neuromethods. 2025;221:127–44. doi:10.1007/978-1-0716-4474-4_8/TABLES/1

19. Aday S, Li W, Karp JM, Joshi N. An in vitro Blood-brain Barrier Model to Study the Penetration of Nanoparticles. Bio Protoc. 2022 Feb 20;12(4):e4334. doi:10.21769/BIOPROTOC.4334 PubMed PMID: 35340294.

20. Vorhees C V, Williams MT. Morris water maze: procedures for assessing spatial and related forms of learning and memory. Nat Protoc. 2006;1(2):848–58. doi:10.1038/nprot.2006.116

21. Lueptow LM. Novel Object Recognition Test for the Investigation of Learning and Me mory in Mice. J Vis Exp. 2017;(126):55718. doi:10.3791/55718

22. Castagné V, Moser P, Roux S, Porsolt R. Rodent Models of Depression: Forced Swim and Tail Suspension Behaviora l Despair Tests in Rats and Mice. Current protocols in pharmacology / editorial board, SJ Enna (editor -in-chief) . [et al]. 2010;Chapter 5:Unit 5.8. doi:10.1002/0471141755.ph0508s49

23. Kraeuter AK, Guest PC, Sarnyai Z. The Y-Maze for Assessment of Spatial Working and Reference Memory in Mice. Methods Mol Biol. 2019;1916:105–11. doi:10.1007/978-1-4939-8994-2_10 PubMed PMID: 30535688.

24. Duarte-Delgado NP, Vásquez G, Ortiz-Reyes BL. Blood-brain barrier disruption and neuroinflammation as pathophysiological mechanisms of the diffuse manifestations of neuropsychiatric systemic lupus erythematosus. Autoimmun Rev. 2019;18(4):426–32. 10.1016/j.autrev.2018.12.004

25. Hammelrath L, Škokić S, Khmelinskii A, Hess A, Knaap N, Staring M, et al. Morphological maturation of the mouse brain: An in vivo MRI and histol ogy investigation. Neuroimage. 2016;125:144–52. doi:10.1016/j.neuroimage.2015.10.009

26. Sjöstedt A. Intracellular survival mechanisms of Francisella tularensis, a stealth pathogen. Microbes Infect. 2006;8(2):561–7. doi:10.1016/j.micinf.2005.08.001

27. Dando SJ, Mackay-Sim A, Norton R, Currie BJ, St. John JA, Ekberg JAK, et al. Pathogens penetrating the central nervous system: Infection pathways and the cellular and molecular mechanisms of invasion. Clin Microbiol Rev. 2014 Oct 1;27(4):691–726. doi:10.1128/CMR.00118-13;WEBSITE:WEBSITE:ASMJ;JOURNAL:JOURNAL:CMR;ISSUE:ISSUE:DOI PubMed PMID: 25278572.

28. VeDepo MC, Flores K, Jacot JG. Chemokine-induced PBMC and subsequent MSC migration toward decellularized heart valve tissue. Cardiovasc Eng Technol. 2021 Jun 1;12(3):325. doi:10.1007/S13239-021-00522-1 PubMed PMID: 33565031.

29. Deshmane SL, Kremlev S, Amini S, Sawaya BE. Monocyte chemoattractant protein-1 (MCP-1): an overview. J Interferon Cytokine Res. 2009 Jun 1;29(6):313–25. doi:10.1089/JIR.2008.0027 PubMed PMID: 19441883.

30. Kwon HS, Koh S. Neuroinflammation in Neurodegenerative Disorders: The Roles of Microgl ia and Astrocytes. Transl Neurodegener. 2020. doi:10.1186/s40035-020-00221-2

31. Lana D, Ugolini F, Nosi D, Wenk GL, Giovannini MG. The Emerging Role of the Interplay Among Astrocytes, Microglia, and Ne urons in the Hippocampus in Health and Disease. Front Aging Neurosci. 2021. doi:10.3389/fnagi.2021.651973

32. Cerbai F, Lana D, Nosi D, Petkova-Kirova P, Zecchi S, Wenk GL, et al. The Neuron-Astrocyte-Microglia Triad in Normal Brain Ageing and in a M odel of Neuroinflammation in the Rat Hippocampus. PLoS One. 2012. doi:10.1371/journal.pone.0045250

33. Shaftel SS, Griffin WST, O’Banion MK. The role of interleukin-1 in neuroinflammation and Alzheimer disease: an evolving perspective. J Neuroinflammation. 2008;5(1):7. doi:10.1186/1742-2094-5-7

34. Montgomery SL, Bowers WJ. Tumor necrosis factor-alpha and the roles it plays in homeostatic and degenerative processes within the central nervous system. Journal of Neuroimmune Pharmacology. 2012;7(1):42–59.

35. Erta M, Quintana A, Hidalgo J. Interleukin-6, a Major Cytokine in the Central Nervous System. Int J Biol Sci. 2012 Oct 25;8(9):1254–66. doi:10.7150/IJBS.4679 PubMed PMID: 23136554.

36. Aloisi F, Carè A, Borsellino G, Gallo P, Rosa S, Bassani A, et al. Production of hemolymphopoietic cytokines (IL-6, IL-8, colony-stimulating factors) by normal human astrocytes in response to IL-1 beta and tumor necrosis factor-alpha. The Journal of Immunology. 1992;149(7):2358–66.

37. Fernandes-Alnemri T, Yu JW, Juliana C, Solorzano L, Kang S, Wu J, et al. The AIM2 inflammasome is critical for innate immunity to Francisella tularensis. Nature Immunology 2010 11:5. 2010 Mar 28;11(5):385–93. doi:10.1038/ni.1859 PubMed PMID: 20351693.

38. Jones JW, Broz P, Monack DM. Innate immune recognition of francisella tularensis: activation of type-I interferons and the inflammasome. Front Microbiol. 2011;2:16. doi:10.3389/fmicb.2011.00016

39. Linehan E, Fitzgerald DC. Ageing and the immune system: focus on macrophages. Eur J Microbiol Immunol (Bp). 2015;5(1):14–24. doi:10.1556/EUJMI-D-14-00035

40. Eichenbaum H, Dudchenko P, Wood E, Shapiro M, Tanila H. The Hippocampus, Memory, and Place Cells: Is It Spatial Memory or a Me mory Space? Neuron. 1999;23(2):209–26. doi:10.1016/S0896-6273(00)80773-4

41. Witter MP, Kleven H, Kobro Flatmoen A. Comparative Contemplations on the Hippocampus. Brain Behav Evol. 2017;90(1):15–24. doi:10.1159/000475703

42. Dantzer R, O’Connor JC, Freund GG, Johnson RW, Kelley KW. From inflammation to sickness and depression: when the immune system subjugates the brain. Nature Reviews Neuroscience 2007 9:1. 2008 Jan;9(1):46–56. doi:10.1038/nrn2297 PubMed PMID:18073775.

43. Gururajan A, Reif A, Cryan JF, Slattery DA. The future of rodent models in depression research. Nat Rev Neurosci. 2019;20(11):686–701. doi:10.1038/s41583-019-0221-6

44. Planchez B, Surget A, Belzung C. Animal models of major depression: drawbacks and challenges. J Neural Transm. 2019;126(11):1383–408. doi:10.1007/s00702-019-02084-y

