## Supplementary figures 1-4 for "Macrophage-mediated neuroinvasion by *Francisella tularensis* elicits neuroinflammation and behavioral alterations"

### Supplemental Figure 1

A

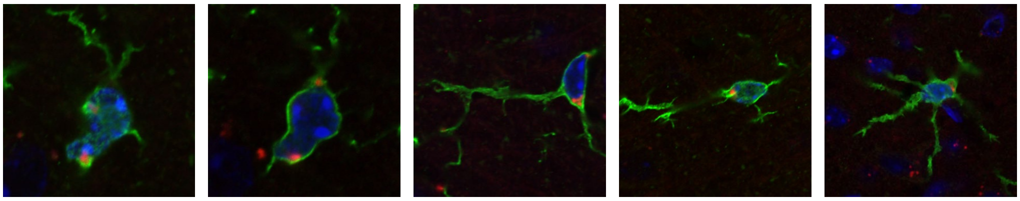

B

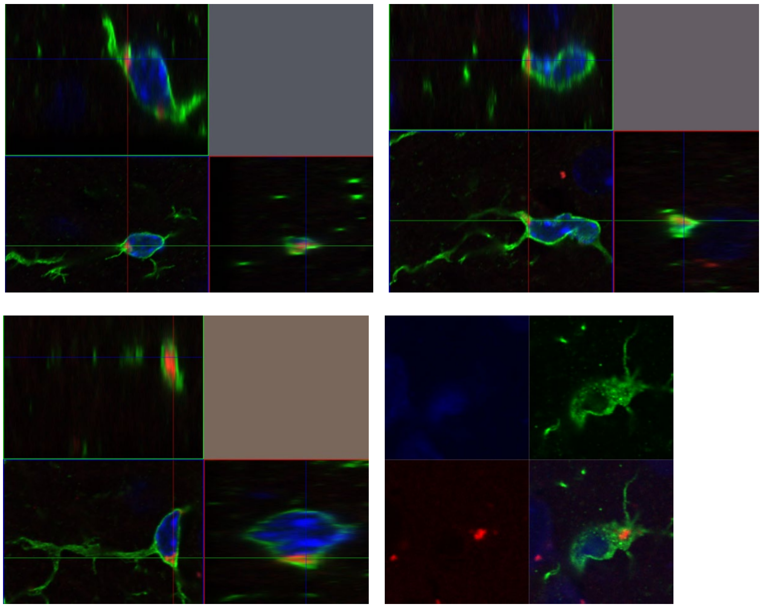

### Supplemental Figure 2

## A

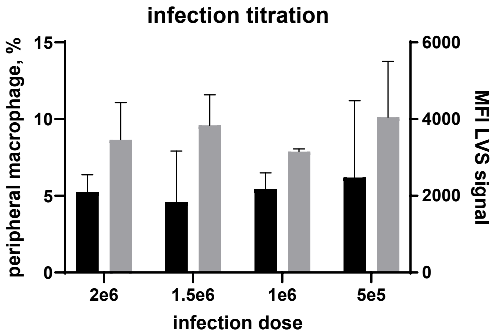


## B

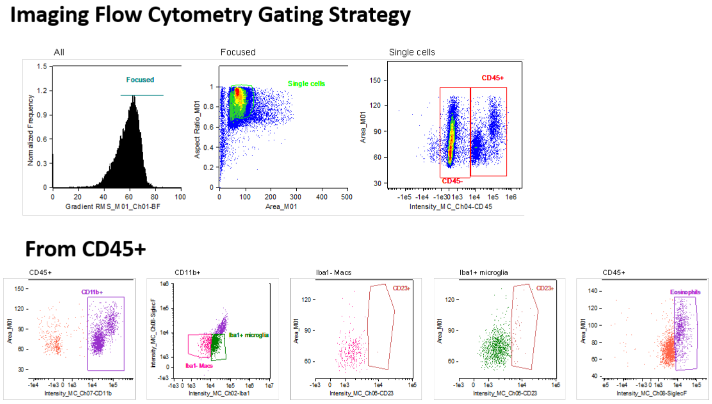


## C

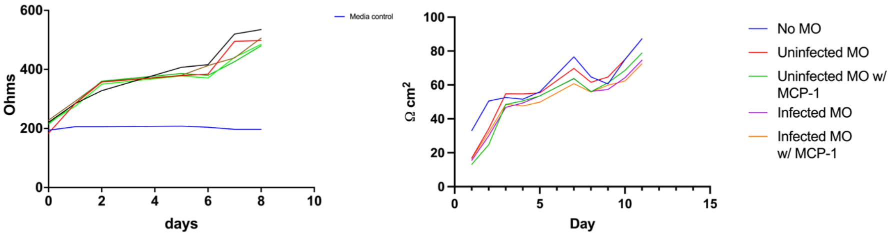


## D

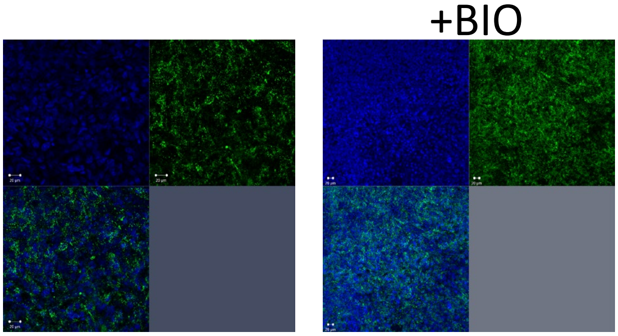

### Supplemental Figure 3

A

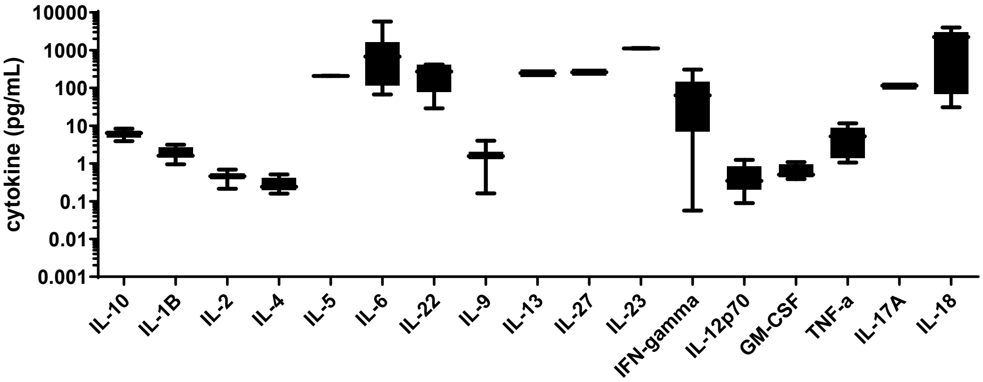


B

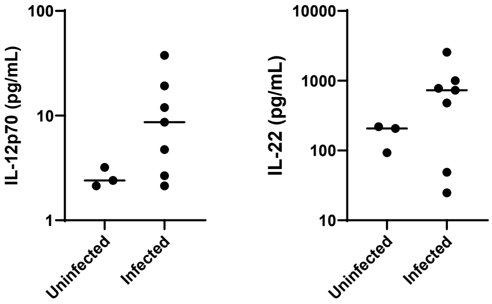

### Supplemental Figure 4

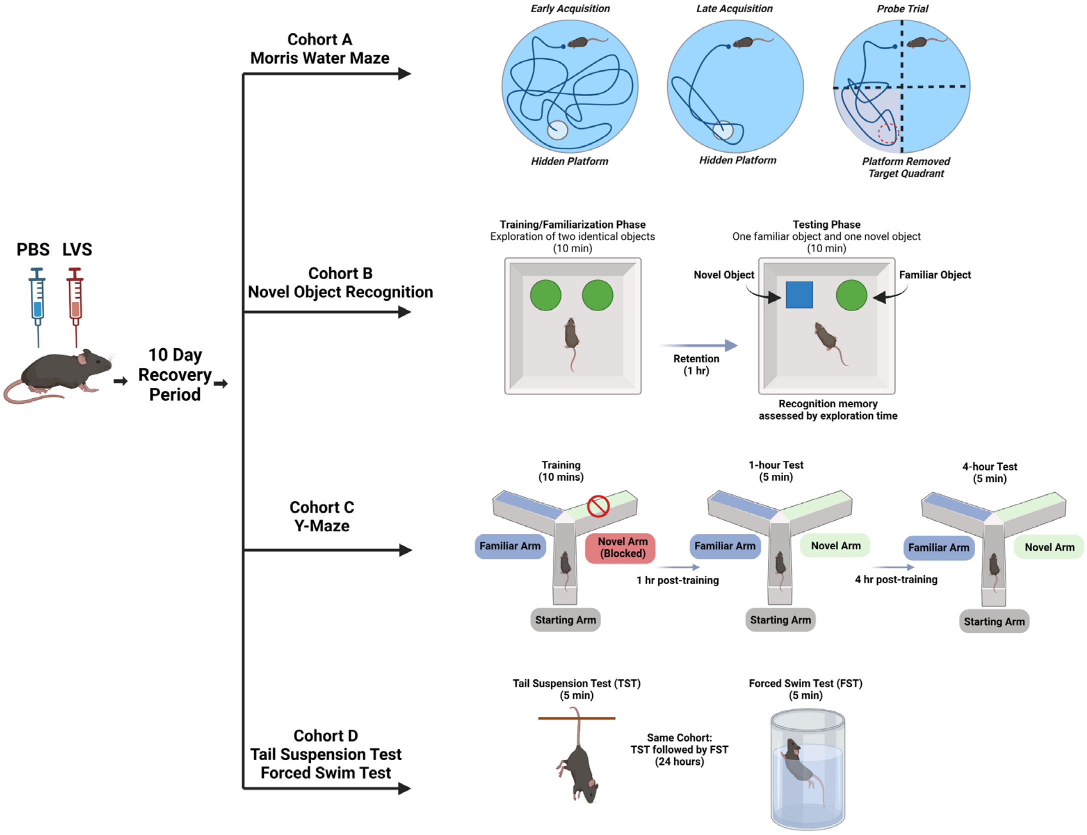
